# “Characterization of Biomarker Expression Profiles in Aged Mice Following Radiation Exposure “

**DOI:** 10.64898/2026.12.14.773899

**Authors:** M Sproull, T Nguyen, Y Fan, Q Chen, D Meerzaman, K Camphausen

**Author notes:** Corresponding Author: Mary Sproull, PhD Radiation Oncology Branch National Cancer Institute 10 Center Drive B3B100, Bethesda, MD USA.

## Abstract

**Introduction:** Developing biodosimetry diagnostic algorithms robust enough for successful application across the general human population, including sex, age, genetic heterogeneity, and comorbidities, remains a challenge for mass-casualty medical management. In the current study, aged mice were used to characterize changes to the blood proteome in animals of different ages at the time of radiation exposure and to test previously developed biodosimetry algorithms.

**Methods:** Blood samples were collected from male and female C57BL6 mice aged approximately 10, 24, and 50 weeks at the time of total-body radiation exposure of 2, 4, or 8 Gy. Samples were collected on days 1, 3, and 7 post-irradiation. Proteomic analysis of 7K analytes using the SomaLogic SomaScan v4.1 assay was used to characterize age- and sex-specific changes in the global blood proteome in response to radiation. Samples were also used to test previously developed radiation exposure prediction algorithms using male- and female-specific C57BL6 algorithms and a multi-sex, multi-strain prediction algorithm.

**Results:** Sex- and age-specific differences in proteomic expression patterns were observed following radiation exposure. The 10-week vs. 24- and 50-week mice and females vs. males showed greater dynamic changes in the blood proteome, as measured by the total number of differentially expressed proteins. Five proteins were identified as significantly altered across all radiation doses, collection time points, age groups, and both sexes. Previously developed algorithms for prediction of radiation exposure were applied to samples from older mice in the current study. Three C57BL/6 models: a sex-inclusive Model 1 (females and males), a female-specific Model 2, and a male-specific Model 3 were applied in the current study, yielding predictive accuracies of 89.4%, 57%, and 89.4%, respectively. Our previously developed multi-sex and multi-strain algorithm also predicted radiation exposure with 95% accuracy, irrespective of C67BL6 age.

**Conclusion:** Our multi-sex, multi-age C57BL6 model shows significant age- and sex-specific differences in radiation response, as measured using the SomaScan 7K proteomics platform. Despite these baseline differences, multi-sex, multi-strain exposure prediction algorithms can be developed to apply to samples of different ages.

## Introduction

Population heterogeneity presents significant challenges for development of medical countermeasures (MCM) for radiation mass-casualty events. Sex, age, race, baseline genetics, and comorbidities all present potential confounders for establishment of uniform policies for medical countermeasure use. Differences in individual radiosensitivity and radiation injury severity complicate medical management in triage situations. The radiation research community has recently highlighted the need to explore understudied populations, as well as the importance of studying a range of age groups and their distinct responses to radiation. Many animal models of radiation exposure have described diverse responses to radiation related to age, sex, species, and strain (*1*). Divergence in manifestation of the hematopoietic form of the acute radiation syndrome (H-ARS) related to sex and age at the time of exposure has been shown in C57BL/6J mice, with concurrent differences in gene signatures of hematopoietic stem cell markers (*2*). Divergence in radiation-induced lethality from the gastrointestinal form of acute radiation syndrome (GI-HRS) relative to age has also been demonstrated, with older mice appearing more radiosensitive than younger mice (*3*). Differences in DNA repair mechanism efficiency related to age, as measured by ATM protein levels and γH2AX foci, have also been shown in C57BL6 male mice (*4*). Taliaferro et al. note that radiation injury and dose response are particularly dependent on age (*5*). In mouse models, exact parameters of “pediatric,” “adult,” and “geriatric” are open to some interpretation, but generally pediatric age can be estimated as (3-8 weeks), young adult (8-12 weeks), and middle-aged adult/ geriatric age range as ≥48 weeks. These age estimates can also vary by mouse strain (*2,6,7*). Efficacy of medical countermeasures across these age groups is also being studied, with some MCM appearing effective across all age groups and others showing a differential effect based on age (*5*). These differences in age-related radiation injury profiles also translate to biomarkers of radiation exposure and their application for biodosimetry. In the current study, we characterized changes in the blood proteome in response to total body radiation exposure in male and female animals across diverse age groups to study age- and sex-related differences in radiation response.

## Methods

### Animal Model

For this study, male and female C57BL6 mice were used, aged approximately 10, 24, or 50 weeks at the time of irradiation. All animals received a single total body irradiation exposure (TBI) using a Precision X-ray source of 2, 4, or 8 Gy. All mice receiving TBI were confined unanesthetized in plexiglass containers. Animals were sourced from Charles River and housed under standard conditions with food and water ad libitum. Plasma was collected by cardiac puncture using a heparinized syringe in Lithium Heparin blood collection tubes (BD Biosciences) on days 1, 3, and 7 post-irradiation. Mice received 2.5-5.5% isoflurane anesthesia during cardiac puncture for blood collection. Plasma was spun at 10,000 RCF for 10 minutes at 4°C, and all samples were stored at -80°C. All animal studies were conducted in accordance with the principles and procedures outlined in the NIH Guide for the Care and Use of Animals, and procedures were approved by the NIH Lab Animal Safety Program under an approved protocol #ROB170.

For male and female 10-week-old mice, groups consisted of 6 animals per dose/time point, and control groups consisted of 20 animals for each respective sex. For male and female 24- and 50-week-old mice, groups consisted of 3 animals per dose/ time point, and control groups consisted of 6 animals for each respective sex. For this study, 280 samples were aggregated, and each sample represents a unique animal.

### Dosimetry

Murine *in vivo* models utilized a Precision X-ray source at a dose rate of 407 cGy/min. Dose rate was calibrated based on the procedures described in the American Association of Physicists in Medicine (AAPM) Task Group Report 61 (TG-61) with regard to the following conditions: X-ray tube potential was 320 kV, half-value layer (HVL) was 0.8 mm Copper (Cu), and source-to-surface distance (SSD) was 50 cm. Dose rate was measured at 2 cm depth in a solid water phantom using a PTW model: N23342 ion chamber and Inovision, model 35040 electrometer.

### SomaLogic SomaScan Assay

Approximately 140 µL of plasma per sample was used for the SomaLogic SomaScan Assay, which uses a novel protein-capture aptamer-based technology (*8*). For this study, the SomaScan Assay v4.1 was used and processed through SomaLogic facilities. The assay included measurement of approximately 7000 analytes. Samples were pooled across three batches: one containing female 10-week-old mice, one containing male and female 10-week-old mice, and one containing male and female 24- and 50-week-old mice. No significant technical batch effects were flagged by SomaLogic’s internal intra- and inter-batch normalization process.

### Statistical Analysis

Data was received as relative fluorescence units (RFU) for 7,596 proteins measured using the SomaScan assay and had already undergone within-plate normalization. Data were then normalized across plates using the medianNormalize function in the SomaDataIO R package, followed by filtering and log □ transformation (*9*). The final dataset included 6,411 proteins for downstream analysis.

Differential protein expression analyses were performed on log □ -transformed RFU values using linear modeling and empirical Bayes moderation in the limma R package (*10*) for comparisons by sex, age, dose, and time point relative to the corresponding controls. Proteins with an absolute log □ fold change >0.585 and a false discovery rate (FDR) <0.25 were considered statistically significant and included in the Venn diagrams.

### Model Testing

Current study samples taken from 24- and 50-week-old male and female C57BL6 mice were tested against previously developed radiation exposure prediction algorithms for 10-week-aged mice (*11*). These included sex-specific and sex-inclusive models for C57BL6 mice and a multi-strain, multi-sex model as detailed in Table 1.

**Table 1:** Binary Multi-strain/Sex Model of Radiation Exposure. Confusion matrices representing predictive accuracy and statistics of binary exposure model algorithms for all study samples, including 24-and 50-week-aged C57BL6 mice. Data sets include merged data irrespective of dose, timepoint, or sex for the exposed and control cohorts. Each sample tested represents a separate animal. Key proteins on which each model algorithm was developed are found in the respective original publications:\**Sproull et al.* (*2024*) *“Comparison of Novel Proteomic Expression Profiles for Radiation Exposure in Male and Female C57BL6 Mice,”* and *\*Sproull et al.* (*2026*) *“A Multi-strain, Multi-sex Murine Model of Radiation Exposure.”*

| **C57BL6 Sex Specific Prediction Models\*** |  |  |  |  |  |  |  |  | **Multi-Strain, Multi-Sex Inclusive Prediction Model\*\*** |  |  |
| **Model 1 (male and female)** |  |  | **Model 2 (female only)** |  |  | **Model 3 (male only)** |  |  | **Inclusive Model** |  |  |
|  | Control | Exposure |  | Control | Exposure |  | Control | Exposure |  | Control | Exposure |
|---|---|---|---|---|---|---|---|---|---|---|---|
| Control | 16 | 6 | Control | 12 | 45 | Control | 16 | 6 | Control | 17 | 0 |
| Exposure | 8 | 102 | Exposure | 12 | 63 | Exposure | 8 | 102 | Exposure | 7 | 108 |
| **Overall Accuracy** |  | **89.4%** | **Overall Accuracy** |  | **56.8%** | **Overall Accuracy** |  | **89.4%** | **Overall Accuracy** |  | **95%** |
| 95% CI | (0.83, 0.94) |  | 95% CI | (0.48, 0.65) |  | 95% CI | (0.83, 0.94) |  | 95% CI | (0.89, 0.98) |  |
| p Value | 1.20E-02 |  | p Value | N.S. |  | p Value | 1.20E-02 |  | p Value | 1.30E-05 |  |

### Results

This study examined dynamic changes in the blood proteome following radiation exposure in male and female C57BL/6 mice across three age cohorts: approximately 10, 24, and 50 weeks at the time of irradiation. We analyzed normalized SomaLogic data for 6,411 proteins to identify differential protein expression after a single dose of total body irradiation (TBI) at 2, 4, or 8 Gy, with samples collected 1, 3, and 7 days after exposure. Given known differences in radiation sensitivity by sex and developmental stage, we performed an initial principal component analysis (PCA) to characterize sample distributions and explore patterns associated with sex and age. Figure 1 shows relative aggregation of pooled control and irradiated samples taken from male and female C57BL6 mice aged 10, 24, or 50 weeks. There are notable differences in distribution between the 10-week-old samples compared to the 24- and 50-week samples. These data indicate that age has a greater influence than sex on proteomic expression profiles.

**Figure 1:**
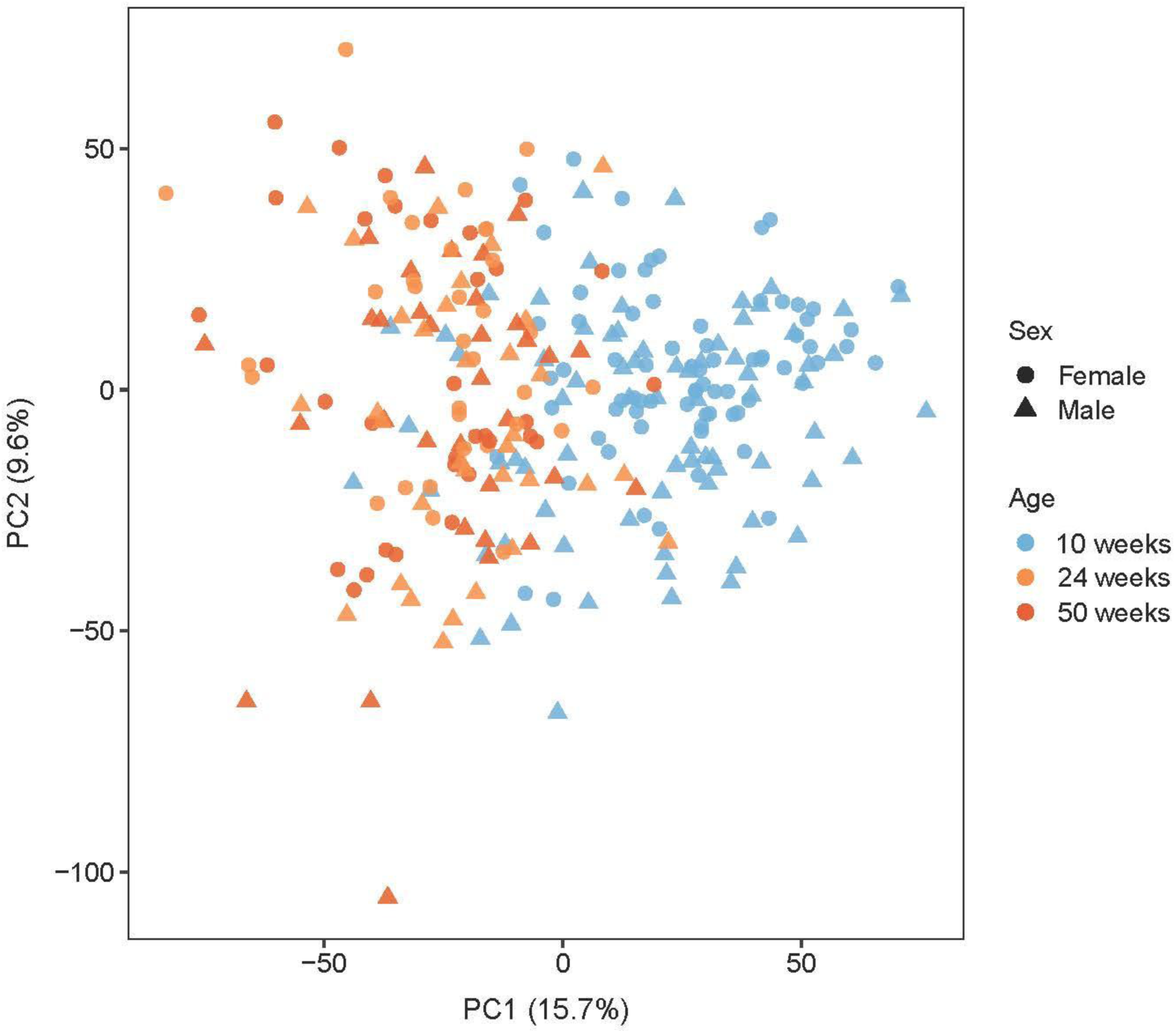
PCA Analysis of Samples by Age and Sex. Represents the sample distribution of male and female C57BL6 animals aged 10, 24, and 50 weeks of age at the time of irradiation, including controls. Each point represents one sample. Colors indicate age group (10, 24, and 50 weeks), and shapes indicate sex (circles, female; triangles, male). PC1 and PC2 denote the first and second principal components, respectively; the percentage of variance explained by each component is shown in parentheses on the corresponding axis.

Age-related differences in the dynamic range of proteomic expression following radiation exposure are shown in Figure 2, where the sum of differentially expressed proteins relative to respective controls is shown, separated by sex and dose. The magnitude of response was greater in the younger 10-week mice compared to the 24- and 50-week-old mice. There were also sex specific trends with consistently higher numbers of significantly altered proteins in females as compared to males in all age groups, except for the 50-week 8 Gy exposure. A dose-dependent increase in the number of significantly altered proteins was also seen for both male and female mice within all age groups, except for the 50-week 8 Gy exposure. The 24- and 50-week-old mice did not demonstrate significantly altered proteins following a 2 Gy exposure.

**Figure 2:**
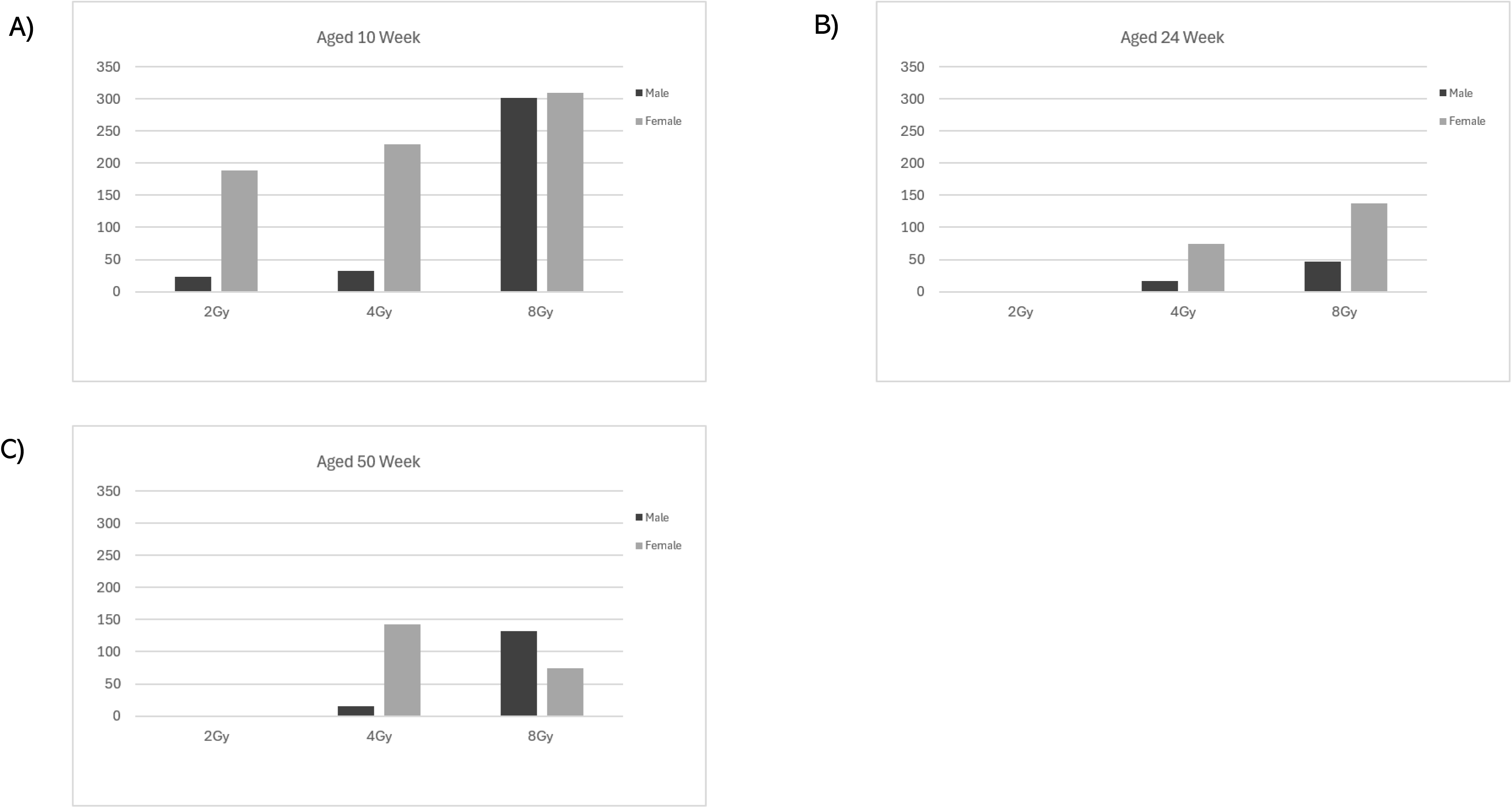
Differentially Expressed Proteins Relative to Dose. Represents the number of differentially expressed proteins relative to age- and sex matched controls (FDR <0.25 and |log2FC|>0.585) in male and female C57BL6 mice receiving 2, 4, or 8 Gy total-body irradiation aged A)10, B) 24, and C) 50 weeks at the time of irradiation.

Figure 3 shows the sum of differentially expressed proteins relative to collection time point post-exposure. Similarly, the magnitude of proteomic expression change was greater in 10-week-aged mice compared to the 24- and 50-week-aged mice. At all time points, females showed a greater number of differentially expressed proteins compared to males, except at the 50-week day 7 time point. Figure 4 shows the number of proteins held in common across all timepoints. Across age groups, the females had more proteins held in common across timepoints: 107 female vs. 10 male (10 week) and 15 female vs. 3 male (24 week), except for the 50-week mice, where this pattern was reversed: 2 female vs. 8 male.

**Figure 3:**
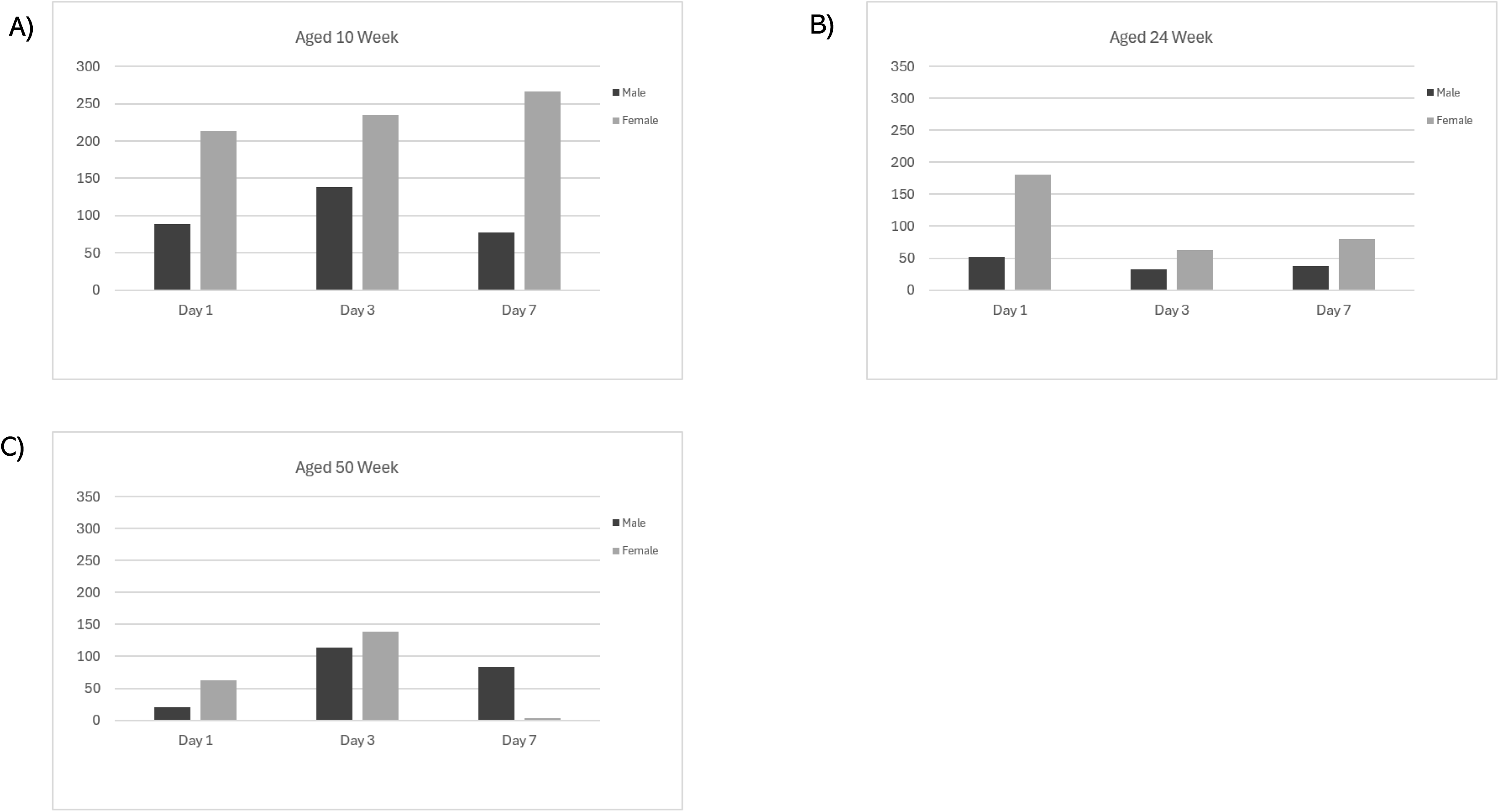
Differentially Expressed Proteins Relative to Timepoint. Represents the number of differentially expressed proteins relative to age- and sex matched controls (FDR <0.25 and |log2FC|>0.585) in samples collected at Days 1, 3, and 7 post-irradiation in male and female C57BL6 mice aged A)10, B) 24, and C) 50 weeks at the time of irradiation.

**Figure 4:**
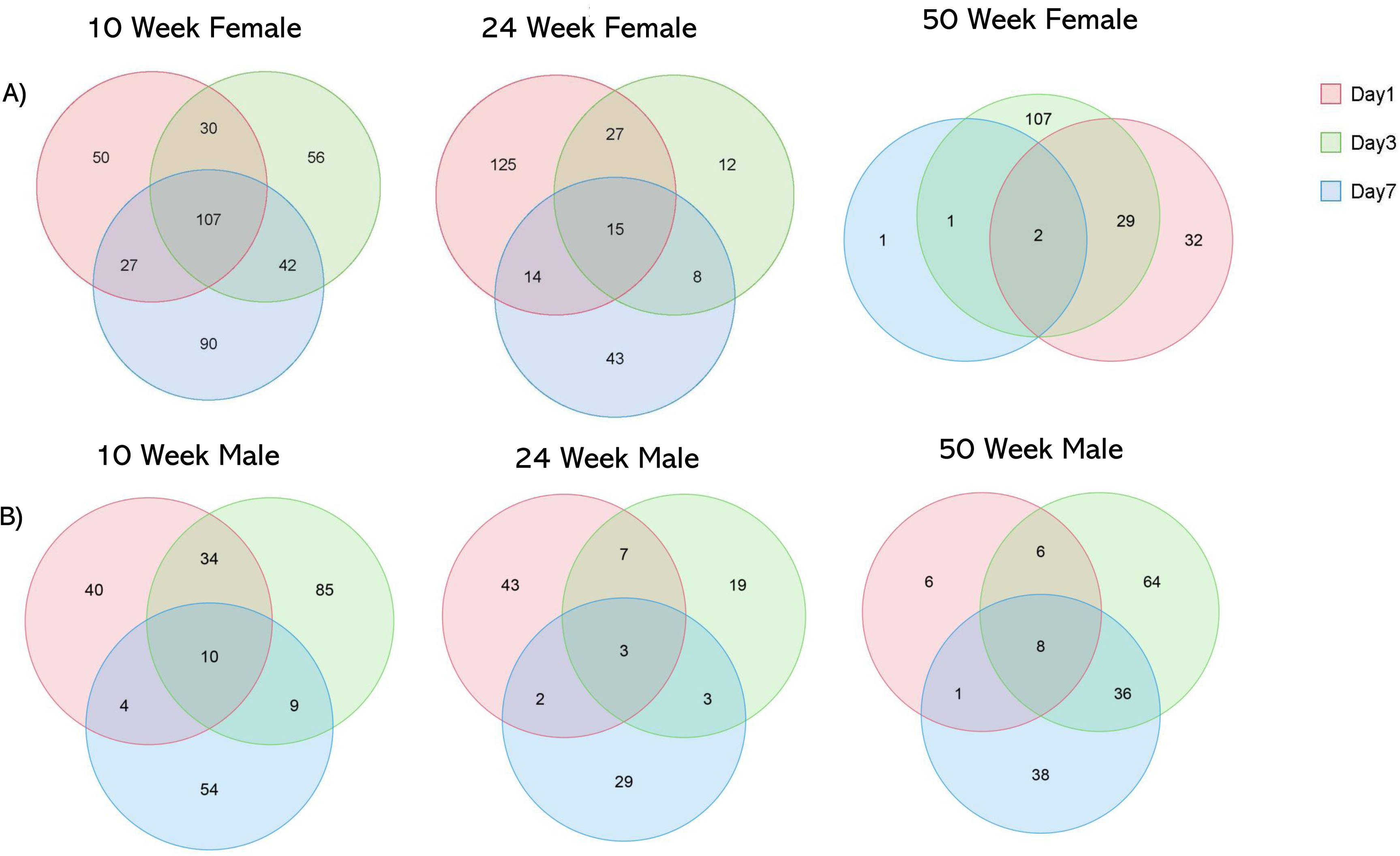
Venn of Differentially Expressed Proteins in Male and Female Animals. Comparison of differentially expressed proteins relative to age- and sex matched controls (FDR <0.25 and |log2FC|>0.585) held in common by time point of collection in A) female and B) male animals aged 10, 24, and 50 weeks at the time of irradiation.

Age-related differences, irrespective of sex, were determined by comparing differentially expressed proteins held in common across all doses, including both sexes. Figure 5 A) shows proteins held in common between 10-week vs. 24-week aged mice and B) 10-week vs. 50-week mice. There were no proteins held in common between the 24-week and 50-week vs. 10-week comparisons (Figure 5C).

**Figure 5:**
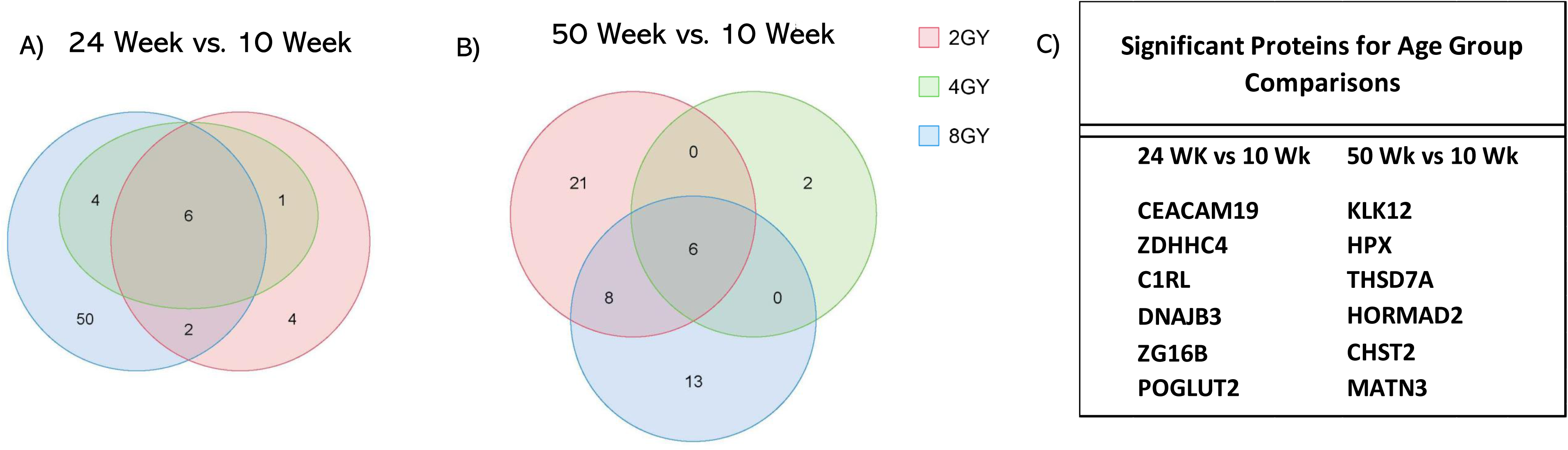
Venn of Differentially Expressed Proteins in Age Group Comparisons. Comparison of differentially expressed proteins relative to age- and sex matched controls (FDR <0.25 and |log2FC|>0.585) held in common by dose in A) 24-week vs. 10-week and B) 50-week vs. 10-week aged mice. C) details the specific six proteins common to all doses for each analysis.

There were, however, five differentially expressed proteins held in common across all time points, doses, ages, and both sexes, as shown in Figure 6. These include CYSRT1 (Cysteine-rich tail protein 1), CD8A (T-cell surface glycoprotein CD8 alpha chain), GDF15 (Growth differentiation factor 15), HTR6 (5-hydroxytryptamine receptor 6), and KRT5 (Keratin 5). A STRING network analysis of these five commonly held proteins, in addition to HMOX1(heme-oxygenase-1), which was specific to females, and EDA2R (Ectodysplasin A2 receptor) and PRKCB (protein kinase C beta type), which were specific to males, is shown in Figure 7. This network shows central associations between these eight proteins, highlighting potential key pathways involved in radiation injury response irrespective of sex or age, such as plasma membrane iron transport, NFkB signal transduction, and many processes related to skin injury.

**Figure 6:**
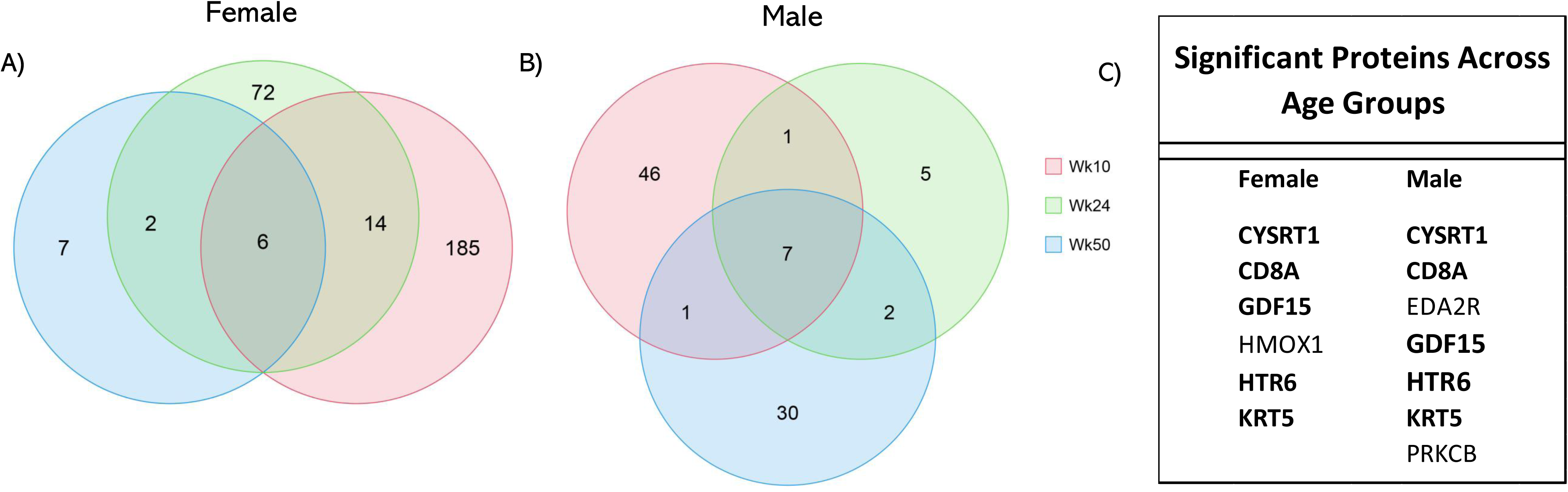
Venn of Differentially Expressed Proteins by Sex. Comparison of differentially expressed proteins relative to age- and sex matched controls (FDR <0.25 and |log2FC|>0.585) held in common across all doses, time points, and ages for A) female and B) male C57BL6 mice. C) details the specific proteins common to all age groups for each sex. Bolded proteins are held in common for both sexes

**Figure 7:**
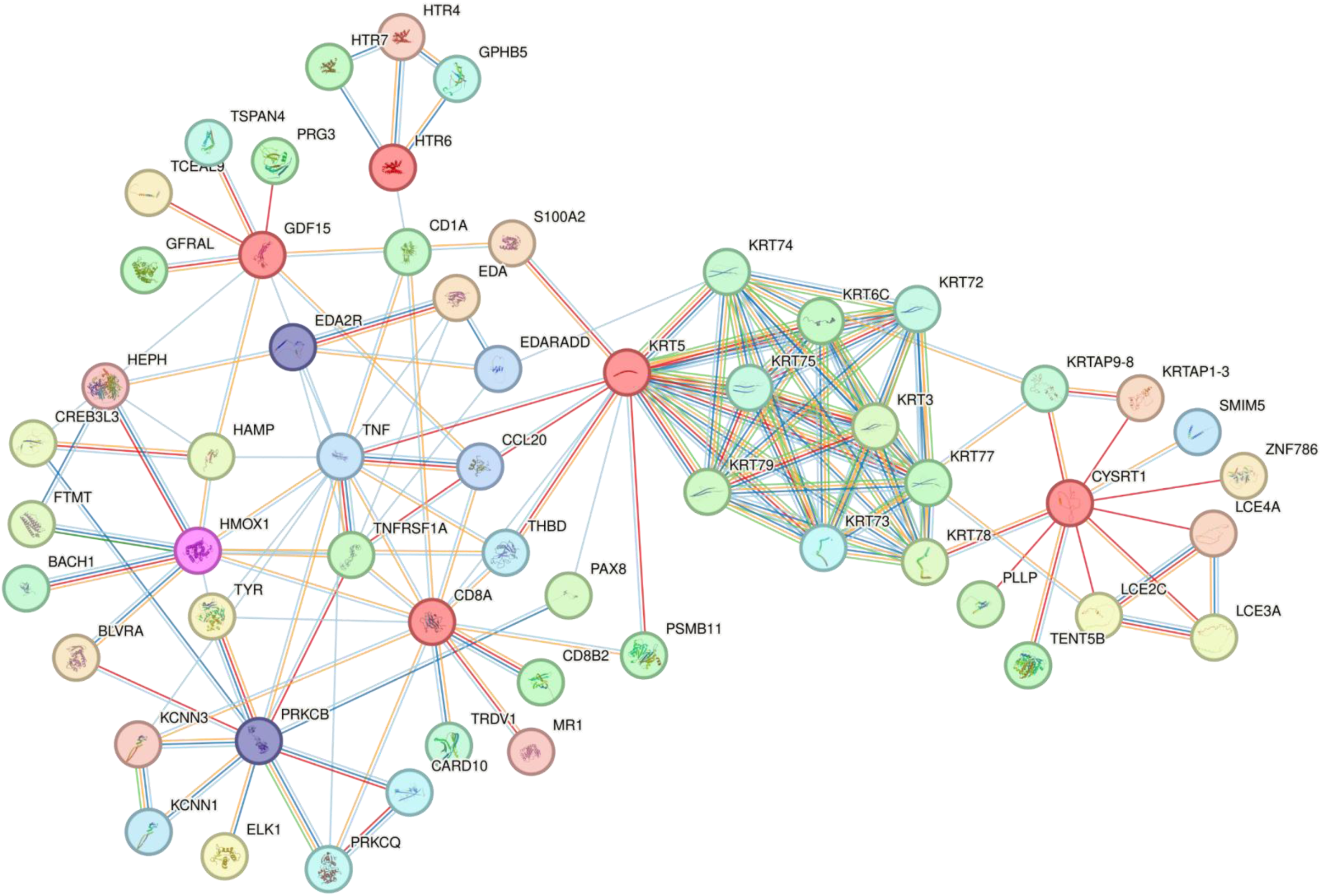
STRING Protein Network. Represents networks of protein interactions centered on the eight proteins held in common between all doses, time points, ages, and sexes, as highlighted in Figure 6, using the STRING platform. Central proteins include the five proteins common to both sexes: CYSRT1, CD8A, GDF15, HTR6, KRT5 (RED color); HMOX1 (PINK color), specific to females; and EDA2R and PRKCB (DARK BLUE color), specific only to males.

Previously, we developed radiation exposure prediction algorithms using proteomic data from 10-week-aged C57BL6 mice, which were either sex specific or sex inclusive (*11*). We also developed a multi-sex, multi-strain exposure algorithm using 10-week-aged male and female C57BL6, C3H/HeJ, and CD1, and female CD2F1 and BALB/c animals (*12*). To evaluate whether our previously developed radiation exposure algorithms were effective at predicting exposure in older mice, we tested current study samples taken from male and female C57BL6 24- and 50-week-aged mice. As shown in Table 1, prediction accuracy in the sex-inclusive single-strain C57BL6 algorithm with aged samples was 89.4%. In the C57BL6 female-specific and male-specific algorithms, the prediction accuracy was 56.8% and 89.4%, respectively. The algorithm developed using a multi-sex, multi-strain approach had a 95% prediction accuracy when tested with male and female 24- and 50-week-old C57BL6 mice. These findings indicate that biodosimetry algorithms can be applied across various murine animal models.

## Discussion

This study highlights significant radiation response differences in the blood proteome of C57BL6 mice specific to sex and age at the time of exposure. Proteomic expression profiles in the current study appeared to align more closely by age than by sex, as the male and female 24- and 50-week-old mice were more similar to each other than the male and female 10-week-old mice. Overall, we saw a weaker response to radiation in the blood proteome of older mice compared to younger mice and a lesser response in males compared to females in all age groups. Though batch effect is a potential limitation, these trends were relatively consistent across dose range and collection time point. However, age-specific differences emerged between 24- and 50-week-old mice, as the proteins shared across doses and sexes in the 24-week vs. 10-week and 50-week vs. 10-week comparisons did not overlap. In addition, five proteins were significantly altered irrespective of age in both the female and male cohorts. These proteins may play key functions in radiation response. Among the proteins shared across all age groups, CYSRT1, CD8A, and GD15 play roles in stress signaling and immune function, and KRT5 and HTR6 (which plays a major role in mTOR signaling) are both involved in pathways associated with radiation injury.

These findings expand our understanding of how age and sex affect radiation sensitivity and biomarker expression profiles following radiation injury. Pediatric and geriatric age groups are generally more sensitive to radiation injury because of ongoing tissue development in the young and a less active immune response in the old. Greater bone marrow activity in younger individuals, coupled with age-related differences in hormone levels, may contribute to increased radiation sensitivity. Immunosenescence, chronic inflammation, age-related declines in DNA repair capacity, and the accumulation of DNA damage may collectively contribute to increased radiation sensitivity in geriatric populations. Age at the time of exposure also shows distinct patterns of stochastic vs. deterministic risk (*1*).

However, the influence of sex on radiation sensitivity is less consistently clear and is also compounded by the combination of sex with age. Some studies show that females are more sensitive to radiation, while others show the opposite. These sex-based trends may also change or reverse across age groups. Many factors may contribute to differences in radiation sensitivity between the sexes, including metabolism, growth rate, body size, and hormone levels (*7*). Age-driven differences in gene expression profiles have been noted between young and old mice, with pathways associated with phagocytosis and apoptosis significantly upregulated in young mice, whereas senescence is more pronounced in older mice (*13*). Radiation sensitivity related to sex and age may also be further complicated by sex- and age-associated organ-specific sensitivities.

Compensating for these confounding factors in biodosimetry assay development is a significant challenge, as a single assay must effectively predict exposure regardless of sex or age. The issue of sex is illustrated by biodosimetry work using gene expression data from ex vivo irradiated human peripheral blood and blood from TBI patients, which found greater accuracy with gender-specific algorithms (*14*). Similarly, a biodosimetry study using the cytokinesis-blocked micronucleus (CBMN) assay with *ex vivo* irradiated human peripheral blood found that gender specific response curves were needed to improve prediction accuracy (*15*). The issue of age is shown in a study which combined CBMN and the dicentric chromosome assay (DCA) on blood samples taken from a wide range of ages and both sexes, noting that amongst demographic variables, age played the greatest role in prediction accuracy (*16*). A recent electron spin resonance spectroscopy (ESR) study also noted that age and sex can affect ESR biodosimetry, finding higher ESR signal intensity in young vs. old and in females vs. males (*17*).

Our previous work building sex-specific and sex-independent biodosimetry algorithms demonstrated that there are significant sex driven differences in proteomic biomarker expression following radiation exposure, yet also enough similarity to develop a single algorithm effective for both sexes (*11*). Expanding on this work, we also demonstrated an algorithm effective at predicting radiation exposure in male and female mice from 5 different murine strains (*12*). Jacob et al. have also demonstrated a mi-RNA based biodosimetry assay that was able to predict exposure across an age range of pediatric to geriatric aged mice (*18*).

Using proteomic signatures from the current study, we assessed the utility of biodosimetry algorithms for radiation exposure previously developed using 10-week-old male and female mice from 5 different strains. Our previously published multi-strain, multi-sex algorithm, built using samples from mice aged 10 weeks at the time of exposure, achieved 95.1% predictive accuracy. In the current study, when tested with male and female C57BL6 mice aged 24 and 50 weeks at the time of exposure, this algorithm yielded a similar predictive accuracy of 94.7%. These findings suggest that biodosimetry algorithms developed using diverse datasets may be broadly applicable to independent, heterogeneous sample populations and that expression patterns in irradiated animals of different ages, strains, and sexes are sufficiently similar to support robust biodosimetry diagnostics with field utility. Efforts to develop biodosimetry algorithms based on differentially expressed gene signatures have yielded similar findings, with noted differences in transcriptomic profiles associated with sex and age, that did not negate the utility of their biodosimetry algorithm to reconstruct dose (*19*).

Characterization of shared proteomic expression patterns across male and female and differently aged animal models highlights potential avenues for development of effective biodosimetry assays. These proteomic data also expand the knowledge base for understanding the complex biological mechanisms involved in radiation injury response and the similarities and differences in these responses related to age and sex. It is particularly important to factor in the effect of age on radiation response mechanisms, as this physiological framework and age-influenced level of immune function determine the magnitude and efficacy of biological radiation response and the potential utility of pharmacologic and diagnostic interventions.

## Acknowledgements

This research was supported in part by funding from the Radiation and Nuclear Countermeasures Program, #Y2-OD-0332-01 NIAID and by the Intramural Research Program of the National Institutes of Health, National Cancer Institute, #ZIA SC 010373. This work utilized the computational resources of the NIH HPC Biowulf cluster (http://hpc.nih.gov).

## Disclaimer

This research was supported [in part] by the Intramural Research Program of the National Institutes of Health (NIH). The contributions of the NIH author(s) are considered Works of the United States Government. The findings and conclusions presented in this paper are those of the author(s) and do not necessarily reflect the views of the NIH or the U.S. Department of Health and Human Services.

